# Rapid CHO Batch Culture Optimization Enabled by High-Throughput Media Formulation

**DOI:** 10.64898/2026.12.09.772488

**Authors:** Matteo Planchestainer, Robert Berisha, Jacob McCowen-Smith, Annie J. Harwood-Stamper, Eugenio Macchiarulo, Colin Jaques, Thomas K. Villiger

## Abstract

Chinese hamster ovary (CHO) cells are the leading host for biologics production and media optimization is a key step in their process development. In this study, we developed an automated high-throughput workflow integrating media preparation via automated liquid handling, 96-deep-well plate (96-DWP) cultivation, and Bayesian optimization (BO) to accelerate media development. The protocol enabled independent control of 18 components of a proprietary medium through reconstruction from individual stock solutions. An initial formulation space was explored using Latin Hypercube Sampling (LHS), followed by BO-guided optimization based on Gaussian Process modeling. The workflow enabled the evaluation of 92 different formulations in each 8-day iteration cycle. LHS identified formulations with up to a 1.4-fold increase in growth rate, while BO further focused the optimization on high-performing regions and identified formulations achieving up to 2.3-fold improvement. Shake-flask validation confirmed the directionality of improvements, resulting in a statistically significant 31% increase in growth rate relative to the reference media. These findings demonstrate the advantages of combining high-throughput experimentation and BO for rapid CHO media optimization, reducing both time and number of experiments.

## 1 Introduction

Chinese hamster ovary (CHO) cells are the dominant host for biopharmaceutical production due to their robust growth, high productivity, and ability to perform human-like post-translational modifications [1]. The biologics market has grown substantially in the past decade driven by increasing demand. The pressure for shorter time-to-market is making rapid CHO-process optimization a key focus of industrial research [2]. Mammalian cell culture performance depends strongly on interactions between the product, cell line, media composition, and process conditions [3]. Culture media can contain tens to hundreds of components, including amino acids, vitamins, salts, trace elements, and growth factors, and their precise combination is a critical driver of any process optimization [4].

Classical approaches such as One-Factor-at-a-Time (OFAT) and Design of Experiments (DoE) have been widely used in media development [5]. While OFAT neglects interactions, DoE enables their systematic analysis in an experimentally efficient manner. However, with increasing dimensionality, even DoE becomes impractical, as the number of required experiments grows rapidly and experimental throughput becomes limiting [6]. More recently, data-driven approaches have been explored to improve efficiency in high-dimensional optimization problems [7–9]. Among these, Bayesian optimization (BO) has gained attention as an adaptive strategy that iteratively proposes new experimental conditions based on previously observed data [10, 11]. Literature provides several examples of BO applied to bioprocess optimization. For example, Narayanan *et al*. successfully defined a new medium for yeast-based recombinant protein production with a claimed 30-fold reduction in the number of experiments compared with DoE [12]. Waibel *et al*. further demonstrated the effectiveness of BO in a multi-objective formulation setting, where conflicting quality attributes were simultaneously optimized for an IgG. The BO framework successfully identified optimized values for nine chosen variables in four rounds using only a total of 33 experiments [13]. Interestingly, Ma *et al*. recently demonstrated that BO is not limited to continuous process variables, but can also be applied to discrete optimization problems, including the identification of operating conditions that improve glycosylation profiles [14].

In parallel, to cope with the high number of experiments, high-throughput (HTP) miniaturized systems such as 96-deep-well plates have seen growing adoption [15], enabling parallel screening of large numbers of media conditions with reduced time and cost [16]. Their implementation has been further enhanced by automated liquid handling, which improves reproducibility and minimizes human error during media preparation. Despite the challenges associated with microliter-scale operation, 96-deep-well plate platforms have been successfully used for high-throughput CHO media screening and optimization, supporting the evaluation of hundreds of formulations during process development [17].

In this study, we developed an automated high-throughput workflow for CHO media optimization integrating miniaturized 96-DWP cultivation, automated media preparation, and BO-guided experimental design. A key innovation of the platform is the systematic optimization of media composition through combinatorial variation of 18 supplemented components on top of a basal medium, enabling exploration of a substantially broader formulation space than conventional supplement screening approaches. This approach was applied to the optimization of 18 components of a proprietary medium to identify formulations that enhanced the growth rate of a CHO cell line producing a monoclonal antibody (mAb) during the initial phase of cultivation.

## 2 Materials and methods

### 2.1 Media preparation and flask testing

Components under investigation (18) were individually prepared as stock solutions in Milli-Q water at concentrations ranging from 0.1 mg/L to 300 g/L. The remaining components constituting the investigated media were premixed and used all together as the basal media. The pH of each stock solution was controlled and, where necessary, neutralized to 6.9 with either 1 M NaOH or HCl (quantities used were minimal and did not impact the osmolarity). A Tecan Freedom EVO liquid handling system (Tecan Trading AG, Switzerland) was used to mix the components according to the required concentrations. The translation of component volumes from an MS Excel file into pipetting instructions for the Tecan Freedom EVO was performed using the open-source package *pyTecanFluent*[18], which generated the corresponding .*gwl* instruction files for execution by the Tecan control software. Media was sterilized with bottle-top vacuum 0.22 µm filter (Corning, United States) for volumes >200 mL or, for the DWP layout, through a 96-well filter plate as described by Vasnarungruengkul *et al*. [19].

### 2.2 Flask culture

Subcultures of the selected CHO cell line were maintained in E125 flasks (Polycarbonate with vent cap, Corning, United States) with a 30 mL working volume in a Multitron incubator (Infors HT, Switzerland) at 36.5 °C, 5% CO_2_, and an agitation speed of 125 rpm. Cultures were inoculated at a seeding density of 0.3 × 10^6^ cells/mL and maintained using a consistent 3-day passaging routine. Viable cell concentration (VCC) and viability were determined using a Vi-CELL XR analyzer (Beckman Coulter, United States).

### 2.3 96-DWP culture

CHO cells from subculture were dispensed under a biosafety cabinet into a sterile 96-DWP (polypropylene, VWR, United States) using a 96-channel electronic pipette (VIAFLO 96, Integra Biosciences, Switzerland) to achieve a seeding density of 0.3 × 10^6^ cells/mL. Media or variants of it were added to reach a final volume of 300 µL per well. Plates were incubated in a Multitron shaker (Infors HT, Switzerland) at 36.5 °C, 5% CO_2_, for 8 days. A fixed fed-batch regime was applied, including daily feeding: basal feed, glucose, anti-clumping agent (Agent A, BE02-058E, Lonza) were added daily using a 96-channel electronic pipette. Viable cell concentration (VCC) and viability were monitored on days 0, 3, 5, and 8 using an HTP Cellaca MX system (Revvity, United States). Measurements were adjusted to match Vi-CELL XR reference data using a predetermined correlation via calibration curve (VCC = 1.23 × VCC_cellaca_ + 0.012).

### 2.4 Optimization design

The BO framework was implemented in Python 3.12: main libraries used for surrogate model generation and candidate generation were BoTorch (v0.6)[20] and GPyTorch (v1.5)[21]. The optimization aimed to maximize the growth rate (µ) using the concentrations of 18 media components as input variables. Prior to model training, all concentrations were normalized to the unit hypercube using the min-max scaling approach. A Gaussian process (GP) from GPyTorch was employed to approximate the objective function. The GP is defined by a mean function *m(x)* and a covariance function *k(x,x′)* such that:

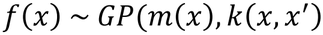

A Matérn 5/2 kernel with automatic relevance determination (ARD) was used to capture nonlinear relationships among the input variables. Kernel hyperparameters and observation noise were estimated by maximizing the exact marginal log likelihood. The GP provided both predictive means and uncertainty estimates that guided the optimization process. Model performance was evaluated using the normalized root mean square error (NRMSE):

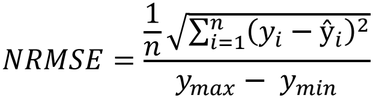

Candidate selection was performed using the quasi-Noisy Expected Improvement (qNEI) acquisition function in BoTorch, which accounts for experimental noise and enables batch candidate generation. Optimization of the acquisition function was carried out using quasi-Monte Carlo sampling based on Sobol sequences to deliver the next candidate formulations. The code was executed on a local machine equipped with an Intel Core Ultra 7 155U CPU and 16 GB RAM. A single Bayesian optimization iteration, including GP training and acquisition function optimization, required ca. 40 min and generated 92 candidate media compositions.

## 3 Results and Discussion

### 3.1 Media from single components

Media was prepared from individually concentrated aqueous solutions of each investigated component and combined either manually or using a programmable liquid handler (Tecan Freedom EVO); the remaining components were premixed and used as a basal medium. Reconstitution of the complete reference media was successful, with no evidence of precipitation. When used for subculturing a CHO cell line in 125 mL shake flasks, no noticeable differences in growth rate nor in cell viability or diameter (Figure S1) were observed relative to the standard powder-based formulation. Moreover, across five independent subcultures using separately prepared media batches, the cell line exhibited consistent growth behavior when compared to the medium formulated from powder (Figure S1A). Notably, automated preparation using the Tecan system required approximately 5 min to produce 200 mL of media in ∼100 pipetting steps, whereas manual preparation by an operator required approximately 2 h.

### 3.2 96-DWP optimization

Following DWP platform set-up, BO was applied to optimize the concentrations of 18 media components (not disclosed) with the objective of maximizing cell-specific growth rate (μ). The initial design space was generated using Latin Hypercube Sampling (LHS), while the subsequent experimental round was guided by the BO framework. Each iteration comprised 92 candidate media compositions together with four reference media, as control, to complete a 96-DWP. To ensure data reliability, all conditions were evaluated in biological duplicates (*i*.*e*., two plates), and data points exhibiting a relative standard deviation (RSD) greater than 20% were excluded from further analysis.

The initial LHS screening revealed substantial variability in growth performance across the explored design space. After applying the RSD < 20% filter, 76 formulations were retained for analysis, of which 57 performed better than the reference media (Table S1). The highest-performing formulation (condition 37) exhibited an approximately 1.4-fold increase in growth rate relative to the reference media (Figure 1). These results demonstrate that adjustments to media composition alone can significantly influence cell growth and confirm that the selected design space contained multiple regions associated with improved performance. Similar findings have been reported for space-filling sampling approaches, where broad coverage of the experimental domain facilitates the identification of high-performing formulations even before iterative optimization is applied [12, 22].

**Figure 1.**
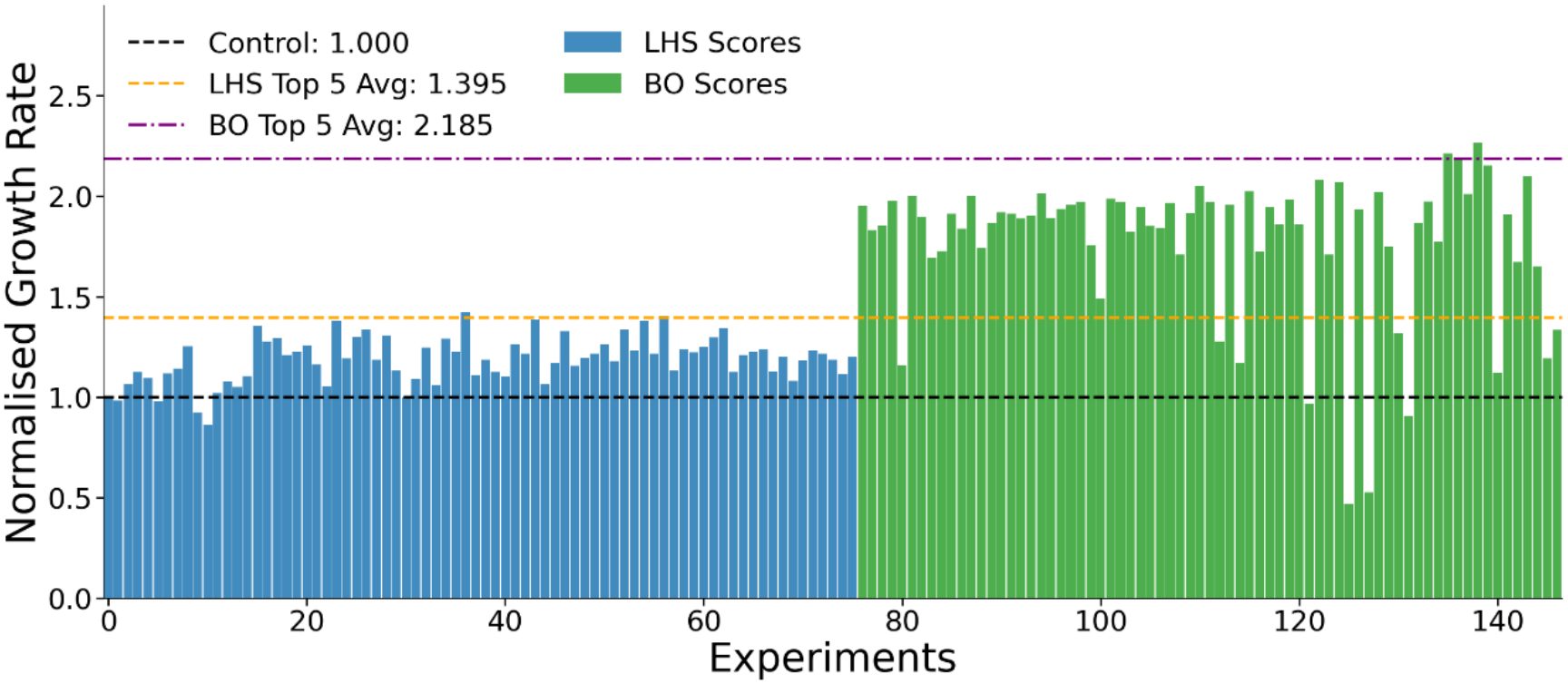
Normalized growth-rate responses of media formulations evaluated during the Latin Hypercube Sampling (LHS; blue bars) and Bayesian optimization (BO; green bars) campaigns. Growth rates are expressed relative to the reference media (black dashed line). Only formulations meeting the predefined quality criterion (RSD < 20% between biological duplicates) were included in the analysis. The orange and purple lines indicate the mean performance of the top five formulations identified by LHS and BO, respectively.

BO framework was then used for the next iteration of optimization. The predictive performance of the Gaussian process (GP) surrogate model was evaluated using regression analysis and 5-fold cross-validation (Figure S2). The model showed agreement with the experimental observations, achieving a coefficient of determination of *R*^2^_*adjusted*_=0.979. Cross-validation yielded an *R*_*CV*_^*2*^ of 0.649 and an *NRMSE*_*CV*_ of 0.144, indicating good generalization performance despite the high dimensionality of the optimization problem. Furthermore, a strong correlation between predicted and measured growth rates was observed (Pearson’s r = 0.808, p <0.001). Together, these results demonstrate that the GP surrogate model accurately captured the relationship between media composition and growth rate and provided a reliable foundation for optimization. The model proposed 92 new formulations for experimental testing, of which 71 passed the predefined quality criterion (RSD < 20%). Notably, 60 formulations outperformed the best condition identified during the initial LHS screening, highlighting the ability of the optimization framework to efficiently focus on high-performing regions of the design space. The best-performing formulation (condition 159) achieved a 2.3-fold improvement relative to the reference media.

### 3.3 Flask validation

To assess the scalability and robustness of the optimization results, the highest-ranking formulations from each campaign stage were validated in five shake-flask cultivations (30 mL in a 125 mL Erlenmeyer flask). Media were again prepared from individual stock solutions using an automated Tecan platform (18 individual components and a basal medium). The best formulation identified during the LHS campaign (condition 37) showed no statistically significant improvement in growth rate relative to the reference media (Figure 2). Conversely, the leading BO-derived formulation (condition 159) yielded a statistically significant 24% increase in growth rate. An additional formulation proposed in a following BO cycle increased growth by approximately 31% relative to the reference media; however, no statistically significant difference was observed between the two BO-derived formulations, indicating that both formulations performed similarly under shake-flask conditions (flask average growth rate controls: 0.62 ± 0.06 d^-1^; DWP average growth rate controls: 0.55 ± 0.04 d^-1^).

**Figure 2.**
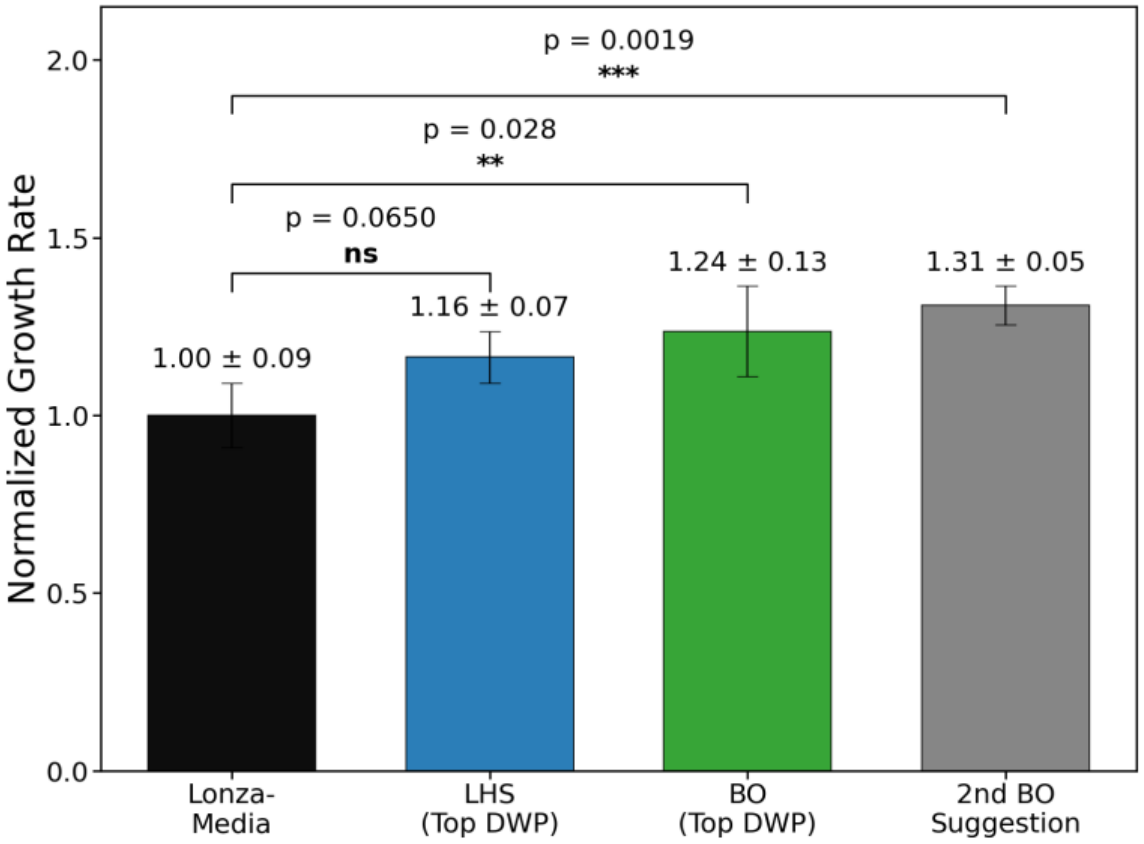
E125 shake-flask validation of media formulations identified through the Latin Hypercube Sampling (LHS) and Bayesian optimization (BO). Growth rates were normalized to the reference media and are shown as mean ± SD (n = 5). The best LHS formulation (condition 37 - blue) increased growth rate by 16% but did not differ significantly from the reference media at the 95% confidence level (p = 0.065). The best BO formulation (condition 159 - green) and a subsequent BO-derived formulation (gray) increased growth rate by 24% and 31%, respectively. ns = not significant; ** p < 0.05; *** p < 0.01.

## 4 Conclusions

These results demonstrate that the Bayesian optimization (BO) workflow is a powerful approach for identifying improved media formulations. By combining the high-throughput capabilities of the 96-DWP platform with the independent control of 18 components, our platform efficiently explored the formulation space and successfully identified conditions that enhanced cell growth performance. Improvements of up to 2.3-fold were observed in DWP after one BO round. This represented a substantial improvement in growth performance; however, it was accompanied by considerable experimental variability. Approximately 20% of the tested formulations (37 of 184) were excluded from the analysis because they failed to meet the predefined quality criterion (RSD < 20% between biological duplicates).

This lower magnitude of improvement observed during shake-flask validation may reflect, at least in part, the selection of the lead formulation from a large experimental space, whereby the apparent performance of the highest-ranking candidate can include both a genuine formulation effect and positive experimental variation. The shake-flask study, conducted as an independent experiment with five biological replicates, therefore provides a more precise estimate of the effect magnitude. Furthermore, part of the observed discrepancy may be attributable to differences in cell-counting methodologies, as distinct cell counter platforms were used at the two scales. HTP mammalian cell culture counting is a recognized challenge, and consistent cell enumeration across analytical platforms can be difficult to achieve. Importantly, the selected formulation maintained a statistically significant 31% increase in growth rate relative to the reference medium under shake-flask conditions, confirming that the screening platform identified a transferable and industrially relevant performance benefit. Given the industrial goal to reduce time from gene to IND (Investigational New Drug) and to increase plant throughput, this statistically significant improvement is very relevant and highlights the potential of the platform as a powerful tool for accelerating media development.

It is noteworthy that these results were achieved using only 184 candidate formulations. While a conventional two-level full-factorial design for 18 variables would theoretically require 262,144 experiments, such an approach would be impractical for media optimization. More efficient DoE strategies, such as I-optimal or response-surface designs capable of estimating quadratic effects, would substantially reduce the required number of runs, typically to around 200 experiments for a system of this complexity. Nevertheless, the present study demonstrates that a data-driven Bayesian optimization workflow can efficiently navigate a high-dimensional formulation space, identifying improved media compositions with experimental effort comparable to, or lower than, that required for advanced DoE approaches while maintaining flexibility for iterative model refinement.

**Electronic supplementary information** accompanies this paper online at: DOI

## Supporting information

Electronic supplementary information

## Author contributions

MP and CJ conceptualized the project; RB executed all the experiments; JMS and AJHS led the experimental design; MP curated the data and wrote the manuscript; CJ, EM, TKV supervised the project; all authors reviewed the manuscript.

## Acknowledgments

The authors want to thank the PS&T unit at Lonza, Slough, United Kingdom for supporting the laboratory activities of the project. This research did not receive any specific grant from funding agencies in the public, commercial, or not-for-profit sectors.

## Ethical statement

During the preparation of this work, the author(s) used M365 Copilot (GPT-5 chat model, 2025) for language refinement. The author(s) reviewed and edited all content produced with the assistance of this tool, verified its accuracy, and take full responsibility for the integrity and originality of the final manuscript. This work represents the author(s)’ own intellectual contribution, and no AI tool is credited as an author.

## Conflict of interest

MP, RB, JMS, AJHS, EM and CJ are employees of Lonza Biologics plc, a commercial contract development and manufacturing organization with a commercial interest in the media development technologies described in this work. TKV declare no conflict of interest.

## Data availability

Data are available upon request and will be given in anonymized and normalized form due to the proprietary nature of the medium and the CHO cell line, which are protected as trade secrets.

