## Supplementary material for "Rapid CHO Batch Culture Optimization Enabled by High-Throughput Media Formulation": Electronic supplementary information

[*] correspondence to: matteo.planchestainer@fhnw.ch


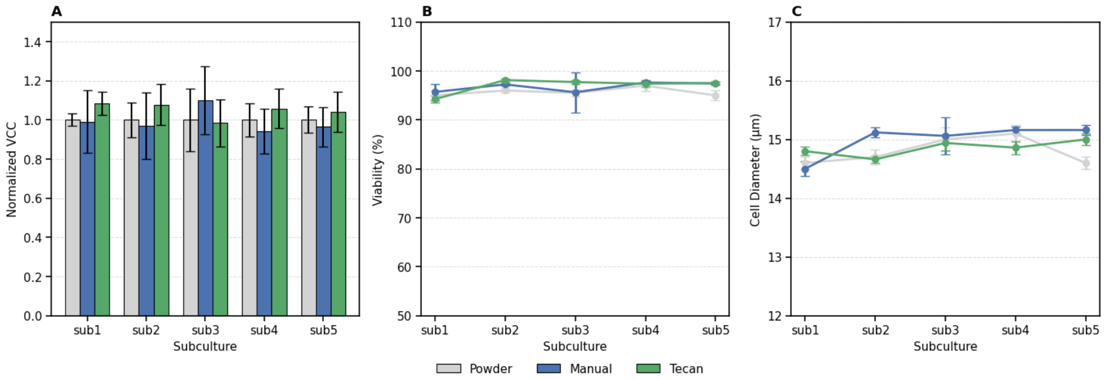


***Figure S1:*** *Validation of automated media preparation over five consecutive subcultures. Cultures were maintained in reference media prepared from powder (gray), manually combined stock solutions (blue), or automatically dispensed stock solutions using a Tecan liquid-handling platform (green). (A) Normalized viable cell concentration (VCC, $10^6$ × cell/mL), (B) Cell Viability %, and (C) average cell diameter in µm. Values represent mean ± SD, n = 5.*

***Table S1:*** *Overview of the LHS and BO campaigns, including the number of tested formulations, retained conditions (RSD < 20%), and key performance statistics.*

| | LHS | BO |
| ---: | :---: | :---: |
| Tot Formulations | 92 | 92 |
| Tot Formulation with RSD < 20% | 76 | 71 |
| Above reference media | 57 | 67 |
| Above best of LHS | - | 60 |
| Mean score | 1.2 ± 0.1 | 1.8 ± 0.3 |
| Max score | 1.424 | 2.268 |
| Top-5 Average | 1.395 | 2.185 |

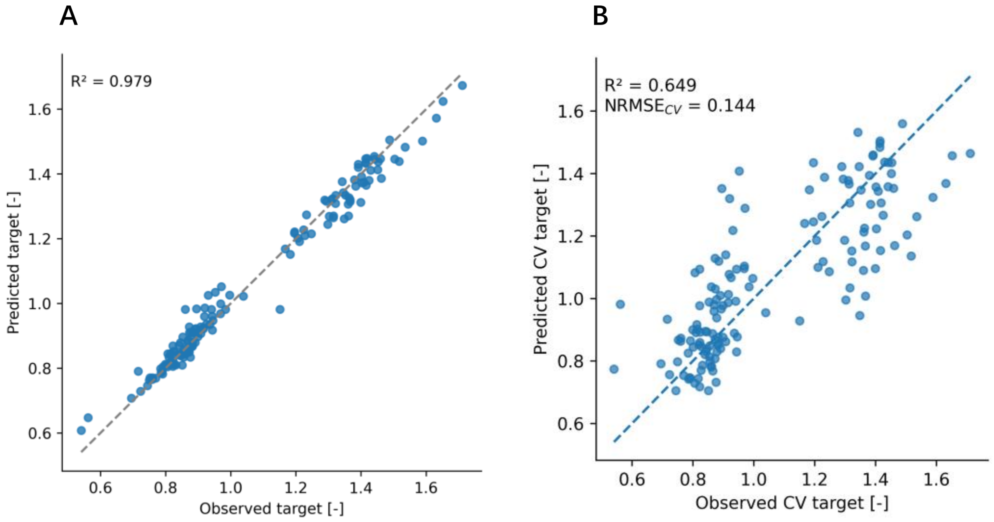


***Figure S2:*** *Evaluation of the model quality of the GP regressor. (A) Parity plot of the training data. The agreement between predicted and measured target demonstrates the model’s ability to map the variance of the experimental data. (B) 5-fold cross-validation parity plot. This serves to verify the predictive performance on unknown data sets.*
